# DeepRoot: Deep learning reveals 3D root architecture and environmental signatures in soil using low-field MRI

**DOI:** 10.64898/2026.12.17.774796

**Authors:** Hongwei Bran Li, William Wheeler, Hilary Fabich, Brock Weers, John Mullet, Neha Koonjoo, Andrew McFarland, Sheng Shen, Bragi Sveinsson, Arpan Das, Mark Conradi, William Rooney, Sakiko Okumoto, Nithya Rajan, Cristine L.S. Morgan, Juan Eugenio Iglesias, Matthew S. Rosen

**Affiliations:** A.A. Martinos Center for Biomedical Imaging, Massachusetts General Hospital and Harvard Medical School, Boston, MA, USA; Computer Science and Artificial Intelligence Laboratory (CSAIL), Massachusetts Institute of Technology, Cambridge, MA, USA; Hawkes Institute, University College London, London, UK; Department of Physics, Harvard University, Cambridge, MA, USA; ABQMR, Inc., USA; Texas A&M AgriLife Research, TX, USA; Department of Soil and Crop Sciences, Texas A&M, TX, USA; Department of Biochemistry & Biophysics, Texas A&M, TX, USA; Department of Horticulture, Texas A&M, TX, USA; Soil Health Institute, Morrisville NC; Department of Diagnostic Radiology, National University of Singapore, Singapore; Department of Physics, Washington University

**Author notes:** Corresponding authors: Hongwei Bran Li, and Matthew S. Rosen.

## Abstract

Root architecture controls how plants explore soil for water and nutrients, but its three-dimensional (3D) structure remains difficult to quantify in soil. Here we present DeepRoot, a deep-learning framework combining low-field magnetic resonance imaging with a super-resolution model trained using stochastic degradation and topology-preserving segmentation. DeepRoot improved voxel overlap, branch detection and skeleton coverage relative to a strong segmentation baseline. Super-resolution increased detected branch number and mean length without a statistically significant shift in mean branching angle. Across matched plants, branch number and mean length correlated positively with harvest measurements. Across soil textures and moisture regimes, DeepRoot revealed distinct architectural signatures: soil texture under water deficit was associated with space filling and architectural density, while moisture regime was associated with age-dependent differences in root depth distribution. DeepRoot thus quantifies *in situ* 3D root architecture as a spatial phenotype, providing a route toward more deployable, non-destructive root phenotyping.

---

Root systems anchor plants to the ground and enable the uptake of water and nutrients from soil profiles required for plant growth.^1^ The nodal root system of bioenergy sorghum, a highly productive drought-tolerant C4 grass, increases in size, complexity, and depth during the growing season.^2^ Root system architecture is a complex spatial phenotype: the distribution of root axes, laterals, depths, angles and occupied soil volume. Traits that contribute to root system architecture are increasingly recognized as targets for improving crop adaptation to drought and resource limitation, because root architecture can influence the extent and distribution of water and nutrient uptake from soils under heterogeneous physical and moisture conditions of *in situ* soil.^3–6^

Measuring root architecture is thus crucial, yet difficult in soil profiles. Conventional harvest-based root phenotyping provides useful endpoint root traits, but excavation, washing and imaging following root suspension in water-filled flatbed scanners alter the topology and geometry of root system architecture. This is especially problematic for root traits such as branching angle, depth distribution and parent–child connectivity, which depend on the in-soil three-dimensional (3D) configuration of roots in soil. While 3D imaging techniques including Computed Tomography (CT),^7–9^ Positron Emission Tomography (PET),^10–12^ and high-field Magnetic Resonance Imaging (MRI)^13–15^ have enabled repeated observations within opaque soil, they face significant barriers to global adoption. X-ray CT relies on ionizing radiation, and repeated longitudinal imaging results in cumulative radiation exposure that may perturb plant growth and development.^16,17^ Similarly, high-field MRI systems provide sub-millimeter resolution but are expensive, immobile, and highly sensitive to magnetic components of soils.

Portable low-field MRI (LF-MRI) represents a field-capable alternative.^18–20^ LF-MRI is non-ionizing, potentially more deployable and less infrastructure-intensive than high-field MRI, making it attractive for greenhouse and near-field phenotyping. The trade-off is image quality: low-field data have lower signal-to-noise ratio (SNR), coarser resolution and acquisition-specific artifacts.^19^ These limitations are especially severe for roots that are small in diameter and highly branched. As a result, extracting useful root phenotypes from low-field MRI requires preservation of fine tubular structures and their topology. Prior computational tools such as DIRT/3D,^21^ RootForce,^22^ and TopoRoot^23^ have advanced 3D trait extraction, but these methods require high-quality, high-resolution inputs.

Here we propose DeepRoot, an LF-MRI-based deep-learning framework designed to recover and quantify in-soil 3D root architecture, as shown in Figure 1. The framework combines super-resolution, topology-aware segmentation and high-resolution 3D root parsing. For super-resolution, the model is trained using paired cleaner and synthetically degraded root volumes, where the degraded inputs simulate low-field MRI characteristics including coil-like intensity bias, anisotropic resolution loss, k-space phase instability, Rician noise, signal drift and root–soil signal dropout. For segmentation and parsing, DeepRoot emphasizes recovery of branching structure, allowing extraction of architectural traits such as number of branches as well as MRI-native 3D phenotypes such as depth distribution, convex-hull occupancy, spatial compactness and branch-density descriptors.

**Figure 1.**
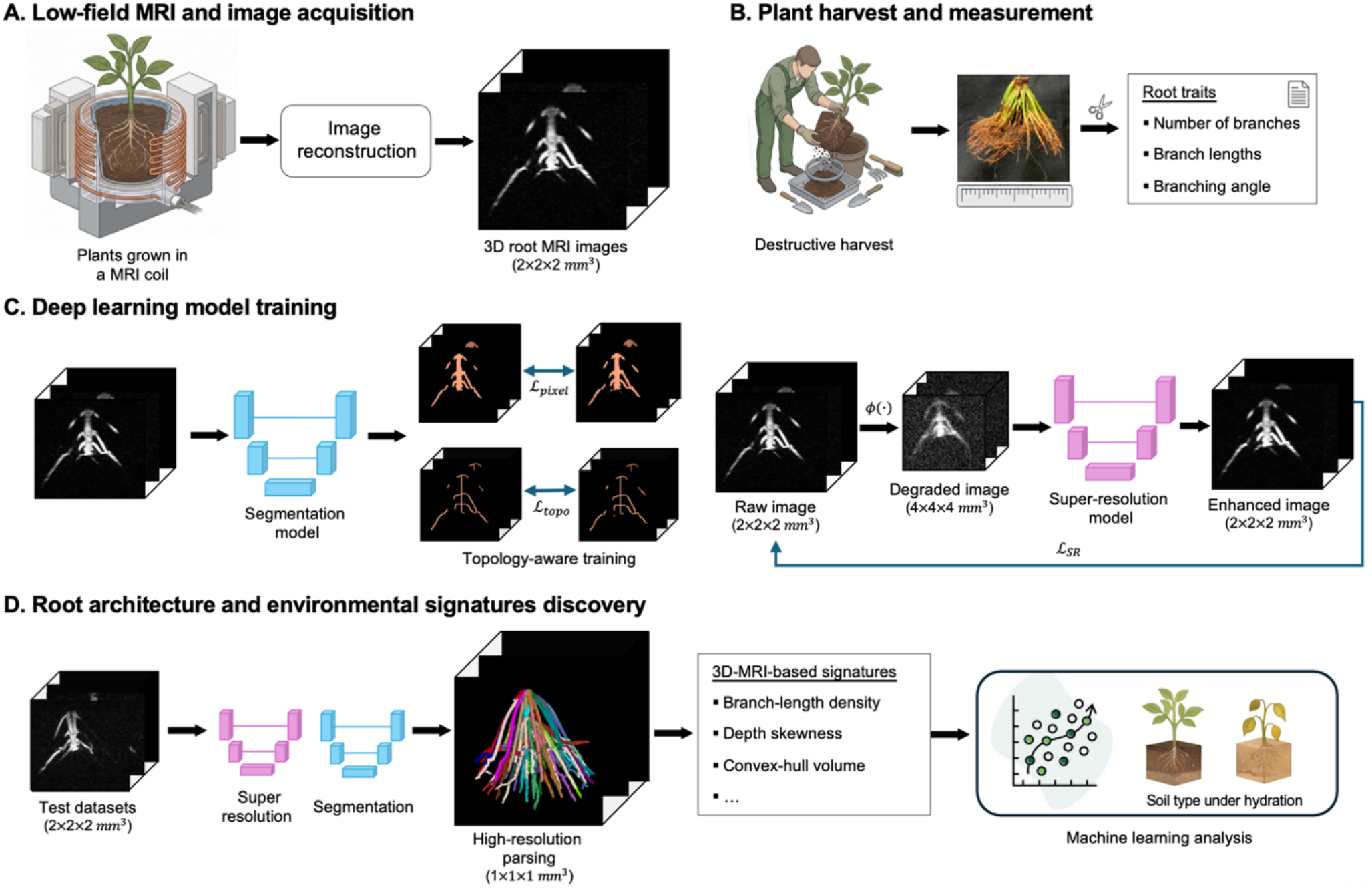
DeepRoot framework for LF-MRI-based 3D root phenotyping. **A**, Intact soil cores containing roots are imaged in an LF-MRI coil. **B**, Destructive harvest provides reference measurements of branch number, length and angle. **C**, DeepRoot combines super-resolution trained using simulated LF-MRI degradation with segmentation trained using voxel-level and topology-aware losses. **D**, During inference, volumes are enhanced, segmented and parsed to extract architectural traits, including branch-length density and depth skewness, for comparisons across soil textures and moisture regimes.

We evaluate DeepRoot in three stages. First, we test whether it improves segmentation quality and topology preservation relative to a strong segmentation baseline (nnU-Net) which is a state-of-the-art segmentation method. ^24^ Second, we compare segmentation-derived traits with harvest-based measurements, distinguishing traits that should agree across modalities, such as branch number and mean branch length, from traits that are expected to differ because they are sensitive to 3D geometry and post-harvest projection, such as branching angle. Third, we apply DeepRoot to water and soil treatments to investigate whether MRI-native 3D phenotypes reveal interpretable signatures of environmental response. In this time-aware cross-sectional analysis, soil texture under water deficit is associated with space-filling and architectural-density features, whereas in the same soil, drying status is encoded more subtly through age-dependent differences in depth distribution.

DeepRoot is publicly available and bridges plant biology and AI to measure roots before removal from soil, complementing harvest measurement and turning low-field MRI into a source of biologically interpretable 3D phenotypes.

## Results

### DeepRoot improves 3D segmentation of sorghum root architecture

We evaluated the segmentation performance of DeepRoot on native-resolution LF-MRI volumes (2×2×2 mm³ voxel size), focusing on the sorghum root system growing in undisturbed soil. DeepRoot’s accuracy was quantitatively assessed against manual reference segmentations. We report the overall volumetric overlap using Dice scores. Since Dice scores alone can obscure topology errors in thin lateral roots, we complemented them with two topology-aware metrics to capture critical continuity and branching: branch detection rate^25^ and skeleton coverage^25,26^. Specifically, branch detection rate measures how many branches are correctly detected, while skeleton coverage measures how much of the root centerline is captured.

DeepRoot was optimized for topological fidelity and markedly outperformed a strong segmentation baseline nnU-Net ^24^ on branch-level metrics (Fig. 2A). Across 18 labeled test roots, DeepRoot achieved higher Dice scores, branch detection rate, and skeleton coverage, with all three metrics showing significant improvement over nnU-Net (Wilcoxon signed-rank test; p **=** 2.29 × 10⁻⁵), as shown in Fig. 2A. While the improvement in Dice score indicates better overall segmentation, the larger gains in branch detection and skeleton coverage highlight that DeepRoot improves analysis of fine lateral branches and correct topology. Representative root reconstructions from plants sampled between 60 and 120 days after planting are shown in Fig. 2B. nnU-Net often produced fragmented structures and missed peripheral branches, whereas DeepRoot recovered more continuous root skeletons and more complete lateral root architecture (Fig. 2B). These results suggest that DeepRoot improves the biological usability of the segmentation masks for downstream 3D architectural analysis.

**Figure 2.**
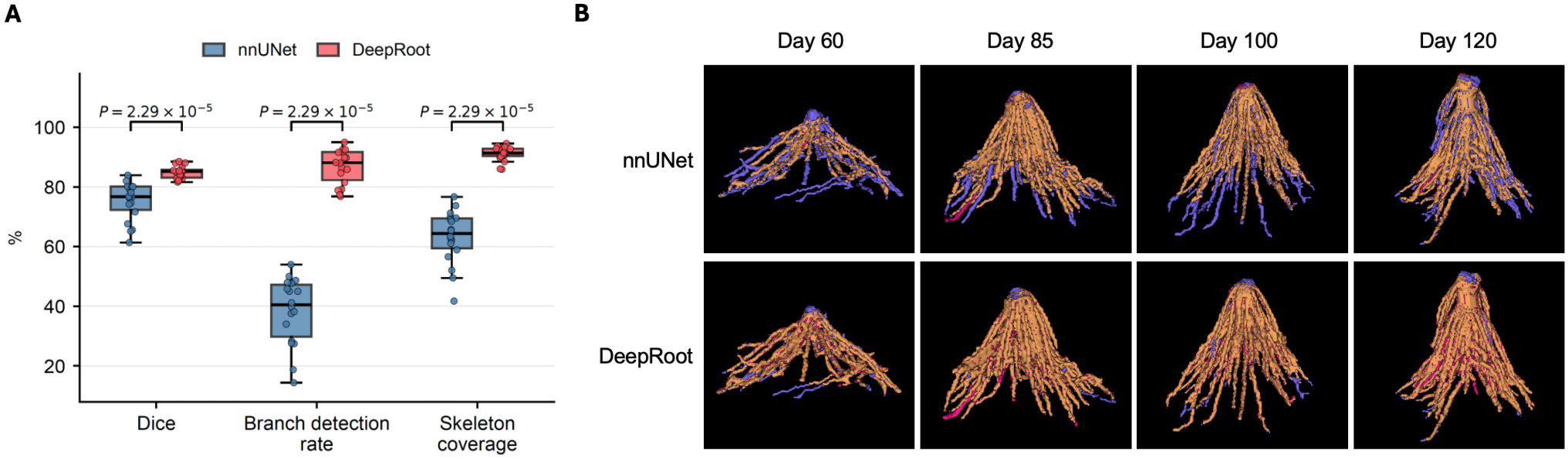
DeepRoot improves 3D root segmentation and architectural completeness in noisy, low-field MRI. **A**, Quantitative comparison of nnU-Net and DeepRoot segmentation performance using Dice score, branch detection rate, and skeleton coverage. Boxplots show the distribution of test-case performance, with individual samples overlaid. DeepRoot significantly outperformed nnU-Net across all three metrics (p = 2.29 × 10⁻⁵), with especially large gains in topology-sensitive measurements. **B**, Representative 3D root reconstructions across plant ages from day 60 to day 120. DeepRoot produced more complete and continuous root architectures, preserving fine branches that are frequently fragmented or missed by the baseline model. (yellow = true positives, purple = false negatives, pink = false positives)

### Super-resolution enhances image quality and recovers fine root architecture

LF-MRI inherently produces images with relatively low resolution and high noise, posing challenges for reliable quantification. To address these limitations, we developed a deep-learning model for 3D super-resolution and denoising. To make the model robust to the characteristics of LF-MRI, we introduced a stochastic degradation process that generated paired examples from in-soil root volumes. We trained the model to recover a cleaner target by super-resolving and denoising the degraded input containing LF-MRI acquisition-specific artifacts (as detailed in Methods).

Representative examples across sampling dates showed that super-resolution improved image sharpness and root contrast in multiple orthogonal views, allowing fine lateral root structures to become more conspicuous before segmentation (Fig. 3A). These visual improvements were reflected in the corresponding 3D root segmentations, where super-resolved inputs yielded cleaner, more continuous architectures across days 60, 85, 100 and 120 (Fig. 3A). Quantitatively, super-resolution and denoising significantly increased the detected number of branches (Wilcoxon signed-rank test; p < 0.001) and mean branch length (p = 0.003), consistent with improved recovery of distal small diameter roots (Fig. 3B). Whole-root volume was significantly lower after super-resolution (p < 0.001), suggesting that the model sharpened root boundaries and reduced diffuse peripheral signal. In contrast, branching angle was not significantly altered (p = 0.535), indicating that the model did not produce a detectable systematic shift in orientation (Fig. 3B). An ablation study further showed that incorporating the acquisition-specific LF-MRI prior better suppressed background noise and yielded more complete segmentations (Fig. S2). Together, these results show that the model recovers root topology from LF-MRI while preserving meaningful 3D geometry.

**Figure 3.**
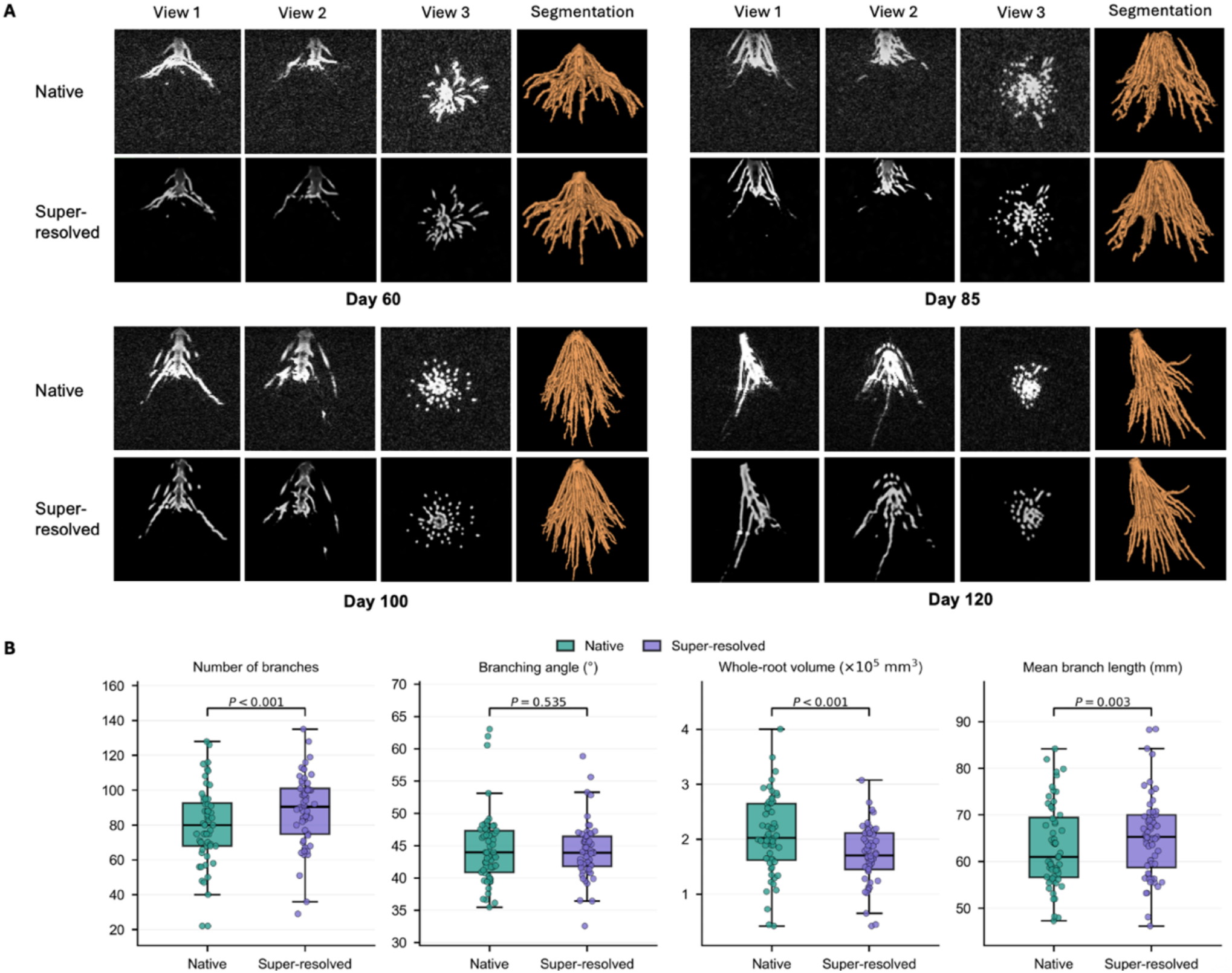
Super-resolution (SR) improves recovery of fine 3D root architecture from LF-MRI. **A**, Representative native and super-resolved MRI views with corresponding DeepRoot segmentations across sampling dates from day 60 to day 120. SR improved root contrast and reduced background noise, enabling cleaner segmentation of fine and distal root structures. **B**, Quantitative comparison of root traits extracted from native and super-resolved images. SR significantly increased the detected number of branches and mean branch length, while reducing whole-root volume, consistent with sharper root boundaries. Super-resolution did not produce a statistically significant shift in mean branching angle.

### Segmentation-derived traits strongly correlate with harvest-based measurements

We next evaluated whether architectural traits derived from DeepRoot’s segmentation were consistent with conventional harvest-based measurements. Across matched roots, DeepRoot-derived branch number and mean branch length showed strong positive correlations with manual harvest measurements, with Pearson correlations of r = 0.72 and r = 0.68, respectively (Fig. 4A). These results show that DeepRoot captured the main patterns in branch number and branch length observed when root systems are analyzed after soil removal. Branching angle showed a weak correlation between methods (r = 0.26, P = 0.051), which may reflect loss of *in situ* root architecture during soil removal prior to imaging as well as differences between 3D and 2D angle definitions.

**Figure 4.**
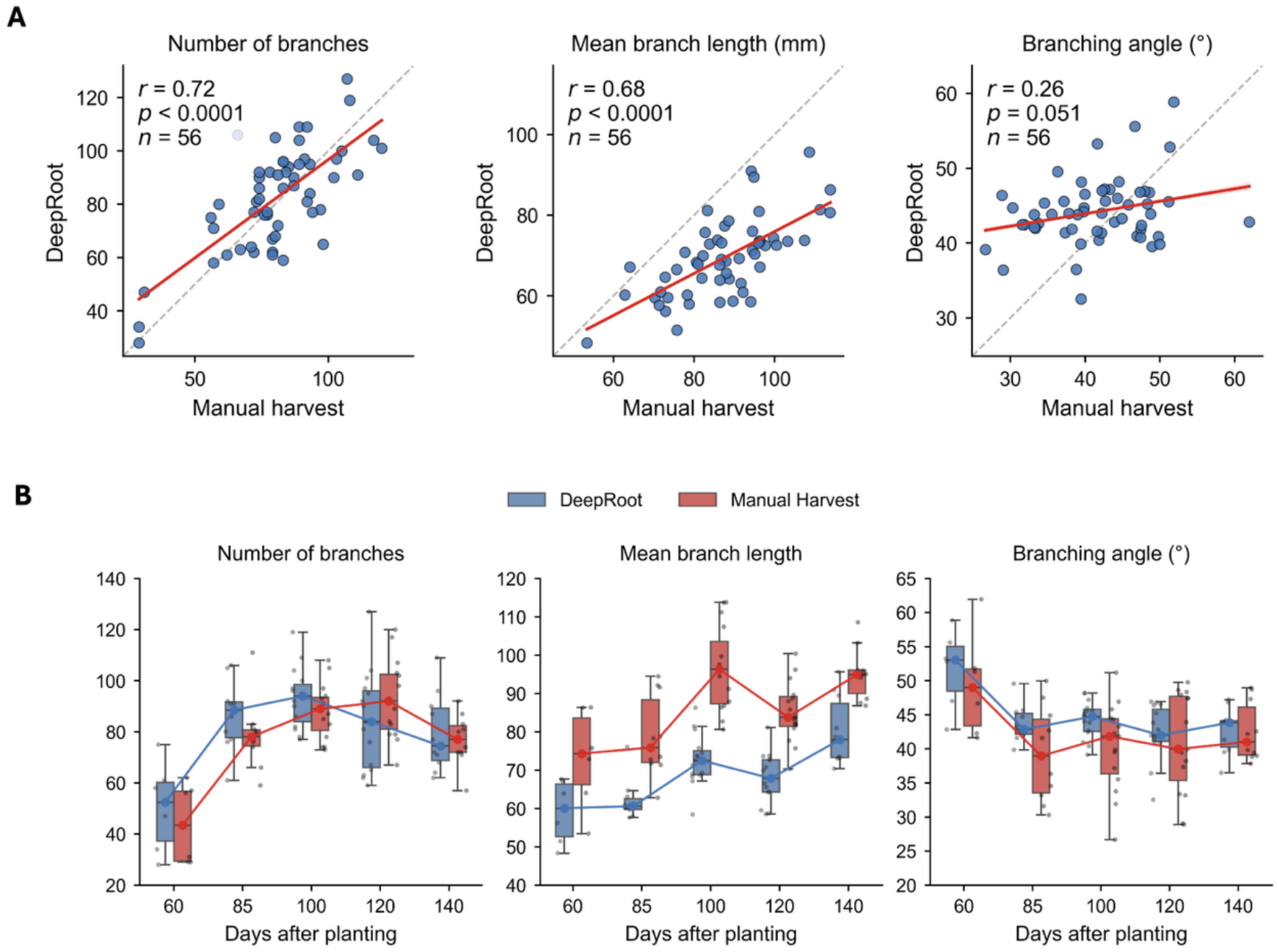
DeepRoot-derived architectural traits are consistent with harvest-based phenotyping. **A**, Correlation between DeepRoot-derived root traits and manual harvest measurements across matched roots. Branch number and mean branch length showed strong positive correlations between methods, whereas branching angle showed a weaker association. **B,** Cross-sectional comparison of DeepRoot and manual harvest measurements across plant ages. Boxplots show trait distributions at each time point, with lines connecting age-specific medians. DeepRoot and manual harvest captured broadly similar age-related patterns for branch number and mean branch length.

We further compared age-related variation in DeepRoot-derived traits and manually measured root traits across sampling dates. Both sets of traits showed broadly similar cross-sectional profiles for branch number, with higher branch numbers at intermediate sampling dates and stable or lower values at later sampling dates (Fig. 4B). Mean branch length was also generally greater among older plants in both measurements, although manual harvest produced higher absolute values, likely reflecting post-harvest root spreading or differences in how branch length is represented in 2D versus 3D. Branching angle showed a comparable age-related pattern overall, with lower values after the earliest sampling date and relatively stable values at later dates. Manual harvest showed greater variation in branching angle. Together, these results suggest that DeepRoot’s segmentations provide reliable quantitative readouts for coarse architectural traits such as branch number and branch length, while geometry-sensitive traits such as branching angle should be interpreted as native 3D measurements rather than direct equivalents of harvest-based 2D projections.

### DeepRoot captures root responses to water conditions and soil texture

We next investigated whether DeepRoot could capture biologically meaningful architectural responses to water availability and soil texture. In the silt loam soil, both DeepRoot and manual harvest revealed patterns associated with water availability in branch number and mean branch length (Fig. 5A). Well-watered plants generally had greater branch number than water-deficit plants, whereas branch number was generally lower among older plants in both soil moisture regimes. Across sampling dates, later-sampled plants generally had greater mean branch length and lower branch number. DeepRoot and manual harvest measurements showed broadly similar patterns across age groups. Although manual harvest produced larger absolute branch-length values, the age-related pattern was consistent with the segmentation-derived measurements.

**Figure 5.**
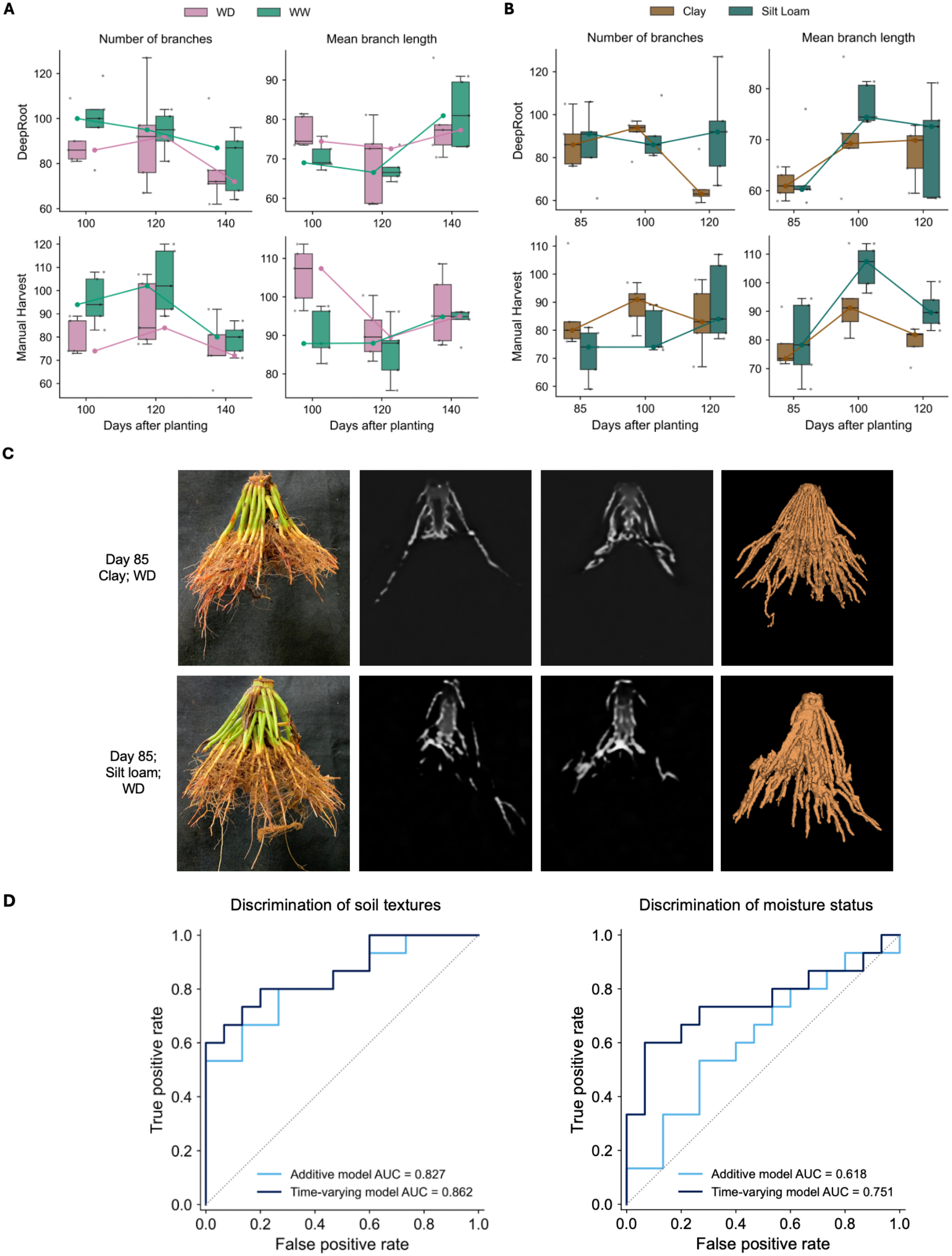
DeepRoot captures age-related root architectural variation and environmental signatures. A, Boxplots compare branch number and mean branch length measured by DeepRoot and manual harvest across plant ages in silt loam under water-deficit (WD) and well-watered (WW) conditions. **B**, Corresponding comparisons between clay and silt loam under WD. **C**, Representative day-85 harvest photographs, MRI views and DeepRoot segmentations from both soil types in the WD groups. **D**, ROC curves show linear support vector machine classification of soil texture (left) and moisture regime (right) using DeepRoot-derived traits. Additive models (light blue) include traits and days after planting; time-varying models (dark blue) additionally include trait-by-day interactions. Different plants were sampled at each date

We then fixed the water condition to water deficit and compared root development in clay and silt loam soils (Fig. 5B). Under drought, soil texture produced a clear architectural modulation. Silt loam had a more extensive root architecture at later sampling dates, especially by day 120, with higher branch number and longer mean branch length than clay. Manual harvest measurements showed a similar tendency, particularly for branch length, supporting the interpretation that silt loam provides a less restrictive growth environment under water deficit. In contrast, roots grown in clay showed a more constrained phenotype, consistent with stronger physical resistance to root growth. As clay soils dry, their bulk density and penetration resistance increase faster than silt loam soils. ^27,28^ Representative day-85 examples further illustrate these soil-dependent differences under water deficit (Fig. 5C). Manual harvest images show visible differences in root spread between clay and silt loam, while the MRI views and DeepRoot segmentation preserve the in-soil 3D architecture.

These results indicate that DeepRoot can recover condition-dependent variation in root architecture across plant ages under both water and soil conditions, capturing the same broad biological trends observed by harvest-based phenotyping while retaining *in situ* 3D structural information.

### Time-aware modeling identifies candidate 3D root signatures

We next extracted features from DeepRoot-derived 3D segmentation to identify candidate geometric signatures of roots growing in contrasting soil textures and soil moisture regimes. Because roots were sampled independently, this analysis was a cross-sectional discovery analysis rather than a same-root longitudinal study. Plant age in days after planting was included as an explicit model input, and we compared an additive model, in which feature effects were assumed to be constant across time, with a time-varying model that allowed feature-by-day interactions.

Among plants assigned to the water-deficit regime, soil-texture classification achieved an AUC of 0.827 with the additive model and 0.862 with the time-varying model. Adding trait-by-day interactions therefore produced a modest improvement in discrimination between clay and silt loam. Stability analysis identified middle-depth volume fraction as the most reproducibly selected root feature associated with soil texture; this feature was greater in silt loam and was stably selected in both model settings (Table 1). In the time-varying model, branch-length density per convex-hull volume also emerged as a stable root trait and was lower in silt loam, suggesting that roots growing in clay formed a more compact architecture, with more branch length packed into a smaller occupied space.

**Table 1.** Stable DeepRoot architectural traits from time-aware 3D signature discovery. Stable root traits were defined as DeepRoot-derived 3D segmentation features selected in at least four of five cross-validation folds grouped by replicate index. Additive models used days after planting plus selected 3D features, whereas time-varying models additionally included feature × day interaction terms. Effect direction was calculated after centering each feature by days after planting.

| **Discovery task** | **Model setting** | **Stable root trait** | **Effect direction** | **Panel AUC** | **Interpretation** |
|---|---|---|---|---|---|
| Soil texture under WD | Additive | Middle-depth volume fraction | ↑ in silt loam | 0.83 | Silt loam roots had a greater proportion of their total root volume in the middle third of the rooting depth range, suggesting a more distributed architecture under water deficit. |
| Soil texture under WD: | Time-varying | Middle-depth volume fraction | ↑ in silt loam | 0.86 | This trait remained fully stable when feature-by-day interactions were included, supporting it as the most robust soil-texture signature. |
| Soil texture under WD | Time-varying | Branch-length density per convex-hull volume | ↓ in silt loam | 0.86 | Clay showed higher branch-length density per occupied hull volume, consistent with a more compact architecture under drought. |
| Moisture in silt loam | Additive | Depth skewness | ↑ in WW | 0.62 | Depth-distribution asymmetry was the only fully stable DeepRoot moisture-associated trait in the static model, although overall classification is modest. |
| Moisture in silt loam | Time-varying | Depth skewness | ↑ in WW | 0.75 | The moisture signal became stronger when feature-by-day interactions were modeled, suggesting that water status is expressed more through age-dependent differences in 3D depth distribution than through a fixed endpoint trait. |

Discrimination of roots growing in silt loam at different soil moisture regimes showed a different pattern. The additive model achieved only modest performance, with an AUC of 0.618, whereas the time-varying model yielded an AUC of 0.751 (Fig. 5D). This suggests that moisture status of the soil is not captured well by a single static root phenotype; instead, the root signal from soil moisture status becomes clearer when timing is considered. The most reproducibly selected root feature associated with soil moisture was depth skewness, which was greater in well-watered plants in both model settings. Thus, the soil moisture response appears to be encoded primarily through age-dependent differences in the depth distribution of the root system rather than through a fixed endpoint trait.

Together, the discrimination analysis and feature-selection summary identify a small, interpretable set of candidate DeepRoot features from super-resolved 3D segmentations. Soil texture under dry conditions was associated with root space-filling and architectural-density features, whereas soil moisture regime was associated with age-dependent differences in depth asymmetry. These findings support DeepRoot as a discovery platform for biologically interpretable 3D root signatures that are difficult to obtain from destructive, post-harvest measurements.

## Discussion

DeepRoot combines LF-MRI, super-resolution and topology-preserving segmentation to quantify root architecture within soil. The results show that image-derived traits capture both conventional architectural variation and spatial signatures associated with soil texture and moisture regime. This extends the practical value of LF-MRI from root visualization to quantitative phenotyping, addressing a bottleneck in connecting root architecture with crop performance.^3,29^ The central contribution is the recovery of biologically interpretable geometry and branching structure from noisy volumetric images. Preserving connectivity is particularly important because root traits are calculated from parsed skeletons. A segmentation can achieve high voxel overlap while fragmenting lateral roots or altering parent–child relationships, compromising subsequent architectural measurements. DeepRoot’s improvements in branch detection and skeleton coverage therefore complement its gains in voxel overlap. Super-resolution further increased detected branch number and mean branch length while reducing whole-root volume, without a statistically significant shift in mean branching angle. This combination is consistent with sharper boundary recovery and improved detection of fine distal structures.

DeepRoot-derived traits agreed most strongly with harvest-based measurements for coarse architectural features, especially branch number and mean branch length. This supports the use of segmentation-derived measurements for capturing major variation in branching and elongation. The weaker agreement for branching angle is not a failure of the 3D measurement; it is a reminder that manual harvest and in-soil MRI observe different biological representations. A washed root is relaxed, flattened and projected. A DeepRoot reconstruction remains embedded in the soil volume. Angle is therefore expected to be more modality-sensitive than branch count or length. We argue that harvest should be treated as a reference rather than a gold standard.

The environmental analyses illustrate the usefulness of DeepRoot-derived traits. Under water deficit, soil texture produced a strong spatial signature in root growth. Silt loam supported a more distributed architecture, whereas clay produced a more compact phenotype, with greater branch-length density within a smaller occupied volume. This is biologically plausible: drying soils impose mechanical impedance to the root, and less available water slows root growth in dry soil. Clay soil more strongly restricts root elongation and soil exploration than silt loam soil. Soil compaction and mechanical resistance are known to alter root system architecture, limiting water and nutrient foraging by changing root growth, branching and penetration. ^33,34^ DeepRoot’s middle-depth volume fraction and convex-hull-normalized branch density therefore quantify how the root negotiates the physical soil space. Soil moisture status showed a subtler signature. In the time-aware models, water status was weakly separable using static 3D features but became clearer when feature-by-day interactions were included. This suggests that soil moisture response is expressed less as a fixed endpoint state and more as an age-associated difference in root distribution. That interpretation fits current root biology models. Drought-adapted ideotypes often emphasize deeper, steeper and metabolically cheaper root systems, while reducing lateral branching density; thereby improving drought tolerance by reducing the metabolic cost of soil exploration and supporting deeper water capture.^35,36^ Yet drought responses are context dependent: soil strength, plant age and carbon allocation can all shape whether roots become deeper, more compact or less branched. Depth skewness may therefore be a useful integrative marker because it captures differences in the spatial distribution of roots in a soil profile rather than a single local trait.

The identification of differences in root signatures associated with variation in soil type and moisture may be one of the most useful outcomes of the study. Soil texture left a relatively stable spatial fingerprint, dominated by space filling and compactness. Soil moisture status behaved more like an age-dependent signal, emerging through differences in root system depth distribution across plant ages. Some root traits may represent stable architectural states; others may represent age- or state-dependent population patterns. Methods that can separate these two modes of response could help identify whether a genotype performs well because it builds a favorable root system early, or because it remodels root architecture in response to changes in the soil environment.

DeepRoot also expands the trait vocabulary available for root phenotyping. Classical traits such as branch number, length, biomass and angle remain important, but they do not fully describe how a root system occupies soil. MRI-native descriptors such as convex-hull occupancy, hull surface-area-to-volume ratio, depth skewness, branch density per occupied volume and vertical alignment quantify architecture at the scale of the whole root 3D system. These features operationalize ideas that plant biologists often describe qualitatively: exploration efficiency, compactness, vertical bias and spatial plasticity. In this sense, deep learning is not only automating measurement but also helping define phenotypes that are difficult to observe by destructive assays.

This study has several limitations. First, the current age-related analysis is cross-sectional. The roots sampled at different ages were independent plants, not repeated measurements of the same individual root systems. Thus, the time-aware models identify age-dependent discriminatory value of root traits at the population level, not true same-root longitudinal trajectories. Second, the current training and validation data cover a finite range of root architectures, soil conditions and sampling dates. Broader testing across genotypes, species, soils and stress regimes will be required to further assess generalizability.

These limitations will be addressed in future work. The most important biological extension is repeated non-destructive imaging of the same plants through stress onset, progression and recovery. Such a design would extend the present time-aware cross-sectional analysis into true longitudinal phenotyping, allowing direct estimation of growth rates, architectural plasticity and early predictors of later stress response. Technically, DeepRoot should benefit from co-optimization of hardware, acquisition and learning: improved coils, calibration phantoms, uncertainty-aware segmentation, and physics-informed reconstruction. Recent LF-MRI research increasingly points to AI-enhanced acquisition and reconstruction as a path toward higher-quality, more deployable imaging ^37–40^.

In summary, by shifting root phenotyping from destructive endpoint measurements toward non-destructive, spatially resolved characterization, DeepRoot provides a foundation for future longitudinal studies of root development, stress adaptation and architectural plasticity, with potential applications in crop phenotyping and the discovery of root traits associated with environmental resilience.

## Materials and Methods

### LF-MRI system for root imaging

We developed a portable LF-MRI system optimized for non-destructive root phenotyping. The design builds on earlier demonstrations that low-field operation (tens of millitesla) mitigates susceptibility artifacts in clay-rich soils that compromise high-field MRI. ^18,19^ Unlike traditional high-field MRI, which is expensive and sensitive to soil paramagnetism, our system emphasizes lower infrastructure requirements, portability, and robustness for controlled-environment and near-field phenotyping.

The LF-MRI magnet was constructed around a solenoidal electromagnet with end-correction windings to improve field homogeneity. Operating at 47 mT (≈2 MHz proton resonance), the system produced a cylindrical imaging volume of 128 × 128 × 128 voxels with a voxel size of 2 × 2 × 2 mm^3^, to capture substantial portions of intact root systems. Gradient coils (X, Y, Z) followed a modified Maxwell/Golay design and were driven by AE Techron 2105 amplifiers, delivering linear encoding while maintaining low power requirements. Radiofrequency excitation and reception employed a quadrature coil (saddle configuration), enhancing signal-to-noise ratio by ∼3 dB compared to linear polarization. Coil cooling was achieved via circulating hydraulic oil and water-chiller loops to maintain temperature stability during extended acquisitions.

The MRI console was a Tecmag Redstone console, powered by portable generators and housed in an air-conditioned trailer for stable electronics operation. Spin-echo sequences with Carr-Purcell-Meiboom-Gill timing were implemented to selectively capture root water signals while suppressing soil water contributions. Typical imaging protocols achieved the 2.0 mm isotropic voxel resolution with acquisition times ranging from 10 minutes (2D projections) to 3 hours (3D volumes), depending on sequence parameters and resolution demands.

### Datasets overview

The study focused on sorghum (Sorghum bicolor), a monocot with a complex, fibrous root system. We acquired a controlled dataset of soil-grown plants sampled with LF-MRI across sampling dates under factorial combinations of soil type and moisture regime. Plants were cultivated in either Roetex (Aquic Hapluert) clay or Weswood (Udifluventic Haplustepts) silt loam (SL) soils, both with mixed mineralogy. The soils were chosen to represent a contrast in clay content, representing different water retention and root proliferation profiles. Plants were cultivated during the spring and summer of 2021. Sorghum was planted in 76 cm row spacing using standard agronomic practices for sorghum. For the first 85 days, natural precipitation provided sufficient water to maintain the plants under well-watered conditions. After 85 days, rainfall ceased, and water deficit (WD) plots dried down with no additional watering, while the well-watered (WW) plots were irrigated to maintain moist soil and good growing conditions.

MRI acquisitions were performed at four sampling dates (60, 85, 100, 120 days after planting), with an additional late time point at day 140 for selected SL cohorts. MRI acquisitions were performed on intact soil cores containing plant roots, collected with a hydraulic push probe, and centered around the stem. Each condition included replicate intact soil cores (n=3 to 5 per group per time point), yielding a dataset spanning Clay-WW, Clay-WD, SL-WW, and SL-WD across the time period, as shown in Table S1. Each plant root core was imaged once and then roots were destructively harvested. After MRI acquisition, plant root cores were soaked in water and refrigerated for two days to loosen the soil and prevent further growth, respectively. Roots were then carefully washed to remove all soil. To calculate flush angle, a photograph was taken of the washed root system and then rotated 90° and another photograph taken.

The photographs were used to measure root angle using the GNU Image Manipulation Program to provide four root angles per flush. Flush angles were averaged for comparison to DeepRoot. After photography, the root systems were destructively harvested and the number of roots and root length were measured. Roots were scanned and analyzed using WinRhizo (Regent Instruments, Quebec, Canada) to generate root length and volume. For each plant, MRI data were paired with destructive harvest at the terminal time point to provide ground-truth counts, lengths, and branching angles of primary lateral roots. The resulting dataset thus enables head-to-head comparison between *in situ* MRI-derived traits and manual harvest measurements, while capturing condition-dependent variation in root system architecture.

### Manual root annotation

Accurate ground-truth segmentation masks are essential for training and validating deep learning models, particularly when dealing with complex root systems. Due to the high-resolution, three-dimensional nature of the data (128 × 128 × 128 voxels), manual labeling was performed with ITK-SNAP ××^41^, an interactive software tool widely used for semi-automatic medical image segmentation. The annotation process adhered to a stringent protocol to ensure both accuracy and topological fidelity: (a) Binary voxel-by-voxel labeling. The primary segmentation was performed by manually labeling root voxels slice-by-slice across all three orthogonal views (axial, coronal, and sagittal). This was necessary to clearly delineate root tips, which can be challenging to distinguish from soil background due to partial volume effects or low signal-to-noise ratio in the LF-MRI data. Brush and interpolation tools were used to accelerate the process while maintaining precision. (b) 3D continuity verification. The most challenging aspect was ensuring the anatomical continuity of individual root branches. To overcome this, the real-time 3D rendering feature of ITK-SNAP was utilized extensively. Annotators dynamically switched between 2D slicing and the 3D rendered volume. The 3D view allowed us to visually track the full trajectory of primary lateral roots (PLRs) and their branching points, ensuring that disconnected segments (often caused by signal voids or artifacts) were correctly linked, and that adjacent but separate roots were not spuriously merged. (c) Quality control. Each completed volume underwent a secondary review by another annotator. The primary focus of the quality control check was the topology of the root system. Specifically, correct classification of root tips (terminal points) and junctions (branching points) was verified.

This human-in-the-loop process resulted in 28 fully annotated binary segmentation masks, which collectively served as the manual reference for model development and evaluation. These 28 masks were systematically partitioned to ensure unbiased testing: (a) Training and validation set (N=10): A total of 10 masks, comprising two scans collected from each of the five experimental time points (days), were used for model development. This set was further subdivided (i.e., 8 for training and 2 for internal validation) to optimize the model’s hyperparameters and monitor for overfitting. (b) Held-out test set (N=18): The remaining 18 masks were entirely held out as a final, independent test set. This set was used exclusively to quantify the unbiased segmentation and topological accuracy of the trained model.

### Topology-aware 3D root segmentation

The first stage of the DeepRoot pipeline is the accurate segmentation of the root system volume, *V_root_*, from the native *I_native_* MRI volume and its super-resolved volume, *I_SR_*. Given the tortuous nature of root structures, standard segmentation models trained solely on voxel-wise losses often fail to maintain the connectivity and anatomical fidelity of the root topology, leading to broken root segments or spurious connections at branch junctions. To overcome this, we train a 3D U-Net architecture with topology-aware optimization.

The segmentation network utilizes a standard 3D U-Net backbone. This choice provides the necessary volumetric context by processing the full 3D input volume, *I_SR_*, through an encoder-decoder structure with skip connections. The encoder progressively down-samples the feature maps to capture global context, while the decoder up-samples the features, incorporating high-resolution details via the skip connections to achieve precise boundary localization. The final layer outputs a probabilistic segmentation map *P̂* ∈ [0, 1], where *P̂*(*v*) is the predicted probability that voxel *v* belongs to the root class.

The network is optimized using a hybrid loss function ℒ*_total_* designed to balance accurate voxel-wise classification with preservation of topological connectivity:

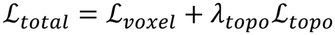

The primary segmentation loss is defined as a weighted combination of Dice Loss ℒ*_Dice_* and binary cross-entropy loss ℒ*_BCE_*:

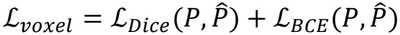

This combination is robust against class imbalance (prevalent in root images where background soil dominates the volume) while simultaneously training the model to distinguish root and background voxels based on voxel intensity probability.

To explicitly enforce the preservation of the root system’s topology, we implemented a *skeleton recall loss* ℒ*_skel_*, as recently proposed ^42^. This loss is an advancement over previous skeletonization losses, offering enhanced differentiability and stability during 3D network training. The core principle involves computing the exact 3D skeleton *S* of the ground-truth segmentation mask *P* via a robust thinning algorithm. The loss then penalizes the network’s output for failing to assign high probability to any voxel that lies on this true centerline:

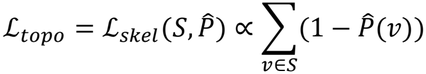

This formulation encourages the network to assign a high probability to any voxel on the centerline of the root graph, thereby prioritizing connectivity and structural integrity. This mechanism is essential for mitigating fragmentation in root segments, encouraging topologically sound output for accurate downstream phenotyping.

### 3D acquisition-informed super-resolution

Low-field root MRI volumes were enhanced using a 3D U-Net trained for joint denoising and super-resolution. Paired training examples were generated synthetically from high-quality root MRI volumes. High-resolution patches were randomly cropped and augmented by rotation, scaling, translation and smooth nonlinear deformation. The corresponding low-field inputs were generated by applying smooth multiplicative bias fields, intensity drift, local signal dropout, anisotropic point-spread blurring, downsampling, k-space phase jitter, readout decay, sparse k-space spikes, complex k-space noise and Rician magnitude noise. The degraded images were then normalized and upsampled back to the high-resolution grid before being passed to the network. The model was trained with Adam using a learning rate of 10^-4^ and an L1 reconstruction loss between the restored image and the clean high-resolution target. During inference, input volumes were robustly normalized, resampled to the target isotropic resolution, processed volume by volume by the trained CNN and rescaled to the original intensity range before saving. More details on simulation of low-field MRI degradation, model training and inference are provided in the supplementary materials.

### Segmentation metrics

We report Dice scores for overall volumetric overlap, but Dice alone does not account for small gaps and topological errors, e.g., in thin laterals. To capture biologically critical continuity and branching, we add branch detection rate and skeleton coverage (length-weighted centerline recall)^25,26^, providing a topology-aware complement to Dice score. All segmentation metrics are computed in 3D on binary volumes after thresholding model outputs.

Let P ∈ {0,1}^Ω^ denote the predicted mask and G ∈ {0,1}^Ω^ the manual reference.

#### Dice score

Voxel-level overlap between prediction and reference is defined as

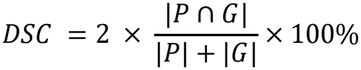

#### Branch detection rate

Branch detection is evaluated on the reference skeleton and its per-branch parsing which involves three steps:

1. Skeletonization and branch parsing (reference only): We obtain a 3D skeleton *S* = skel(*G*) via morphological thinning and parse it into individual branches by (i) removing junction voxels (neighbor count > 3, (ii) 26-connectivity component labeling, and (iii) pruning components shorter than 5 mm. This yields an integer branch-ID map *B*: Ω → {1, …, *N*} on skeleton voxels.
2. Per-branch coverage. For each branch b, with voxel set S_b_ = {x ∈ Ω: S(x) = 1 ∧ B(x) = b}, we define coverage below:

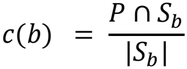

1. Detection criterion and rate. A branch is detected if c(b) ≥ τ with τ = 0.8 by default. The branch detection rate is then:

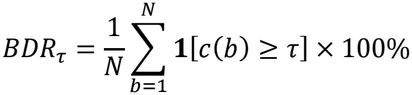

#### Skeleton coverage (length-weighted centerline recall)

Global recovery of the reference skeleton voxels by the prediction is:

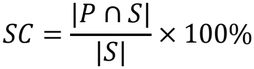

where S = skel(G). This constitutes a length-weighted recall of centerlines (voxel-count along S), complementing the per-branch BDR.

### Skeletonization and branch-wise parsing of root segmentation masks

Binary root masks were post-processed to obtain branch-level architectural traits. For each segmentation volume, only the largest connected component was retained to remove isolated segmentation fragments, and internal holes were filled before skeletonization. The binary mask was then reduced to a one-voxel-wide three-dimensional skeleton using 3D skeletonization. The pipeline was designed to preserve the dominant axial structure of the root system while reducing small disconnected fragments and over-counted trunk-like branches.

For an input volume *I*, the binary root mask was defined as:

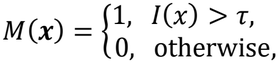

where τ = 0.5 was used as the default threshold. The physical voxel spacing was read from the header and used in all length, volume and thickness calculations, so that branch traits were expressed in physical units rather than voxel units. The whole-root volume was calculated as the number of foreground voxels multiplied by the voxel volume.

The skeleton was parsed using a depth-guided distal-to-proximal tracing procedure, related to previous path-based reconstruction of MRI root images. ^43^ A growth axis was specified, with the default set to the third image axis. For each skeleton voxel, a physical depth value was assigned according to its coordinate along the growth axis and the corresponding voxel spacing. At each iteration, the unassigned skeleton voxel with the largest depth value was selected as a putative distal tip, and a continuous path was traced back through neighboring skeleton voxels toward lower depth values. Tracing stopped when the path reached an already assigned skeleton branch or when no unassigned neighboring skeleton voxels remained. This produced a robust multi-base parsing scheme: disconnected skeleton components that could not be connected to the existing tree were retained as independent dominant branches rather than being discarded.

The physical length of each traced branch b was computed from the ordered skeleton coordinates,

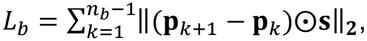

where **p***_k_*_+1_ and **p***_k_* are consecutive skeleton voxels, s is the voxel spacing vector and ⊙ denotes element-wise multiplication. Branches that connected to an existing assigned branch were labeled as lateral branches; paths that did not connect to a parent branch were labeled as dominant branches.

Side branches shorter than the minimum branch-length threshold were pruned during parsing. The default side-branch threshold was 5 mm, consistent with that used in previous MRI root analysis. ^14^

A light post-processing filter was applied to remove short dominant-branch fragments. This step was introduced because small disconnected or duplicated trunk-like skeleton fragments can be incorrectly labeled as dominant branches. The longest dominant branch was always retained. Other dominant branches were retained only if their length exceeded an adaptive threshold,

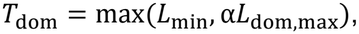

where *L*_min_ = 5 mm by default (same as the threshold used in the harvest setting), α is empirically set to 0.25 and *L*_dom,max_ is the length of the longest dominant branch. Dominant branches shorter than *T*_dom_ were removed from the parsed skeleton. Lateral branches were not removed by this dominant-branch filter.

After filtering, all foreground root voxels were assigned to the nearest remaining skeleton branch using Euclidean distance transform. This generated a branch-labeled root volume in which each root voxel inherited the label of the closest parsed skeleton branch. Removed dominant fragments therefore did not discard nearby root tissue; instead, their associated voxels were reassigned to the nearest retained branch.

Branch thickness was estimated from the distance transform of the binary root mask. For each parsed branch, the distance-transform values at skeleton voxels were extracted and doubled to approximate local diameter. Mean and median branch thickness were then calculated across skeleton voxels assigned to each branch. Branch volume was computed from the number of root voxels assigned to the branch multiplied by the physical voxel volume.

Branch flush angle was estimated using a local principal-direction analysis. For each branch, skeleton coordinates were converted to physical coordinates. A local coordinate set was selected within a fixed physical distance from the branch origin, with a default window length of 10 mm. Singular value decomposition was applied to the centered local coordinates, and the first right-singular vector was used as the local branch direction. The direction was oriented away from the branch origin and compared with the global growth-axis direction. The flush angle was calculated as:

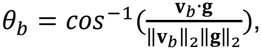

where **v***_b_* is the local branch direction and **g** is the global growth-axis direction. Angles were reported in degrees.

### Root traits derived from segmentation masks

All traits are computed on the super-resolved (SR) 3D prediction and evaluated on the common voxel size and grid. Let voxel spacings be (s_x_, s_y_, s_z_) in mm; volumes are *voxel counts* × *s_x_s_y_s_z_* (*mm*^3^) and lengths are centerline path-lengths in mm. We derive 12 root traits from 3D segmentations into five categories:

(1) Architectural counts and lengths:

(i) *Primary lateral root (PLR) count*. Number of first-order laterals obtained from the skeleton graph after branch parsing ^23,25^, restricted to branches whose parent is the main axis.

(ii) *Mean PLR length and per-PLR length list.* Length of a branch *b* is the geodesic path-length along its skeleton voxels:

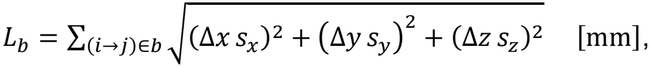

and the plant statistic is the arithmetic mean over PLRs.

(iii) *Higher-order branch count.* Number of skeleton branches with generation ≥2 in the parsed tree (children of PLRs or deeper), after the same length pruning.

(2) Branching geometry:

For each PLR attachment, we define the unit vector *û* along the local primary-axis (parent) and *v̂* along the first segment of the lateral; the 3D angle *θ* is:

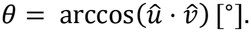

Angles < 5^∘^ and branches < 5 voxels are excluded to remove noise. We note that two-dimensional projection can increase or decrease measured branching angles relative to the native 3D geometry.

(3) Volumetric and space-filling descriptors:

Volumetric and space-filling descriptors quantify overall root volume and how efficiently and compactly roots occupy the accessible soil volume, using total root volume, convex-hull volume, hull occupancy (%), and the hull surface-area-to-volume ratio (lower = more space-filling).

(i) Total root volume: V_root_ = #{P = 1} s_x_s_y_s_z_)(mm^3^)

(ii) Convex-hull volume: volume V_hull_ (mm^3^) of the 3D convex hull of root voxels/skeleton points; computed from the triangular mesh of Hull({x: P(x) = 1}).

(iii) Hull occupancy (%): How fully the accessible soil volume is occupied:

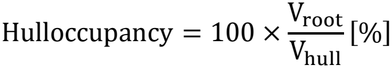

(iv) Hull SA:Volume. surface-area-to-volume ratio A_hull_/V_hull_ (mm^−1^) ; lower values indicate more space-filling morphology.

(4) Depth distribution metrics:

Depth is measured along the imaging *z* axis in physical units with 0 at the shallowest segmented voxel (plant-relative surface) and increasing downward.

(i) *Max depth*: max{z} over root voxels (mm).

(ii) *Center-of-mass depth*: voxel-weighted mean depth (mm).

(iii) Depth percentiles: the 50th and 90th percentiles of the empirical depth distribution of root voxels (mm).

(5) Per-branch volumetrics:

(i) *Mean primary-branch volume*. Using the branch-ID map from the parsed skeleton, assign each root voxel to its nearest branch via Euclidean distance transform; the per-PLR volume is the sum of assigned voxels × *s_x_s_y_s_z_* (*mm*^3^). We report the plant-level mean across PLRs.

### Time-aware machine-learning analysis of image-derived root phenotypes

We performed a supervised classification analysis to determine whether root phenotypes extracted from DeepRoot segmentations contained information about soil texture and moisture status after accounting for sampling dates. The classification relied on a linear support vector machine while preserving the biological interpretability of the selected root traits. Two binary classification tasks were evaluated.

For soil-texture classification, the dataset was restricted to plants grown under water-deficit conditions, and clay was compared with silt loam, with silt loam defined as the positive class. Only sampling dates represented in both soil groups were included. These shared sampling dates were days 85, 100 and 120 after planting.

For moisture classification, the dataset was restricted to plants grown in silt loam, and water-deficit plants were compared with well-watered plants, with well-watered plants defined as the positive class. The shared sampling dates were days 100, 120 and 140 after planting. Restriction to common sampling dates ensured that class membership was not determined by the presence or absence of particular sampling dates.

The candidate DeepRoot feature set comprised biologically interpretable descriptors of whole-root size, surface area, convex-hull geometry, bounding-box occupancy, depth distribution, lateral spread, principal-axis geometry, skeleton topology, branch architecture, branch thickness and spatial complexity. Image identifiers, voxel dimensions, array dimensions, source-file information and processing-related metadata were excluded. Manual-harvest measurements of branch number, mean branch length and mean flush angle were analyzed separately as a destructive-phenotyping reference.

All data preprocessing and feature selection were nested within the cross-validation procedure. Within each training fold, features were excluded when more than 20% of their values were missing, fewer than six finite observations were available, or their variance was effectively zero. Missing values were replaced using feature medians estimated from the training fold and applied unchanged to the held-out samples.

We compared two linear support vector machine formulations. The additive model included standardized days after planting and the selected root features:

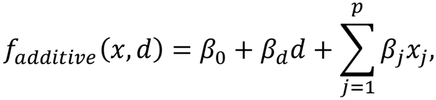

where *d* denotes standardized plant age in days after planting, and *x_j_* denotes the *j*-*t*ℎ selected root phenotype. This formulation assumed that the association between each root trait and environmental condition remained constant across sampling dates.

The time-varying model additionally included interactions between each selected feature and standardized days after planting:

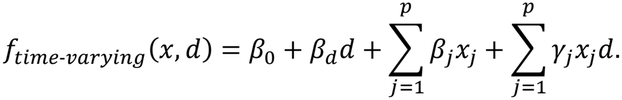

The interaction coefficients *γ_j_* allowed the discriminatory contribution of each root phenotype to vary across sampling dates. Plant age in days after planting was centered and scaled using the mean and standard deviation of the training fold. All model predictors were subsequently standardized using parameters estimated exclusively from the corresponding training data.

Feature selection was performed independently in every training fold. For the additive model, the linear effect of days after planting was first removed from each candidate feature using the training observations. Features were then ranked according to their univariate discriminatory strength, quantified as the absolute deviation of their receiver operating characteristic AUC from 0.5.

For the time-varying model, each feature was evaluated using both its original value and its interaction with standardized days after planting. The stronger of the two univariate discrimination scores was used for ranking. Candidate features were considered in descending order and retained when their absolute Pearson correlation with previously selected traits was below 0.90. At most five DeepRoot-derived features were included in each model. For the manual-harvest analysis, at most three available harvest traits were included.

Classification was performed using a linear support vector machine with a regularization parameter of C=1, balanced class weights and a maximum of 3,000 optimization iterations. Model hyperparameters and maximum feature-panel sizes were fixed before evaluation and were not optimized using held-out observations.

Generalization performance was estimated using grouped five-fold cross-validation by replicate index. In each fold, all observations associated with one replicate index were held out across both environmental classes and all included sampling dates. This produced five non-overlapping test folds, each containing samples from both classes. All observations from a held-out plant remained excluded during feature filtering, imputation, feature selection, and model fitting.

### Code availability

The source code for DeepRoot, including the implementations and containers for super-resolution, topology-preserving segmentation and downstream 3D root phenotyping, is publicly available at https://github.com/MattRosenLab/DeepRoot.

### Data availability

The authors declare that the data supporting the findings of this study are available within the article and its supplementary information. Raw data are available from the corresponding author upon request. Materials used in this study are commercially available.

## Acknowledgments

H.B.L. was supported by a Swiss Postdoc Mobility Fellowship. M.S.R. acknowledges the generous support of the Kiyomi and Ed Baird MGH Research Scholar award. The information, data, and work presented herein were funded in part by the Advanced Research Projects Agency-Energy (ARPA-E), U.S. Department of Energy, under award number DE-AR0000823. M.S.R. acknowledges the funding from the U.S. Department of Energy, Office of Biological and Environmental Research, under award number DE-SC0023334. The views and opinions of the authors expressed herein do not necessarily state or reflect those of the United States Government or any agency thereof.

## Author contributions

H.B.L., H.F., J.E.I. and M.S.R. conceived the study and designed the DeepRoot framework. H.B.L. and J.E.I. developed the topology-aware segmentation and super-resolution algorithms. W.W., B.W., J.M., W.R., A. M., N.R., S.O., and A.D. managed plant cultivation, irrigation treatments, and performed all destructive harvest validations for sorghum. H.F., M.C., N.K., and M.S.R. led the design and engineering of the portable LF-MRI hardware. N.K. contributed to MRI sequence optimization and data acquisition protocols. B.S. developed initial processing pipelines for 3D MR images. H.B.L. performed the analysis and discovered the geometric signatures of soil and moisture status. S.S. and C. M. edited the manuscript. H.B.L. and M.S.R. wrote the manuscript with input from all authors.

## Supplementary Materials

**Table S1.** Distribution of plants across imaging days and treatments. Counts per day for soil type (clay, silt loam [SL]) and moisture regime (Well-watered [WW], Water-deficit [WD]); rightmost and bottom rows give totals; overall n=56.

| Days after planting | Clay-WW | Clay-WD | SL-WW | SL-WD | Total (per day) |
|---|---|---|---|---|---|
| 60 | 3 | 0 | 3 | 0 | 6 |
| 85 | 0 | 5 | 0 | 5 | 10 |
| 100 | 0 | 5 | 5 | 5 | 15 |
| 120 | 0 | 5 | 5 | 5 | 15 |
| 140 | 0 | 0 | 5 | 5 | 10 |
| Total (all days) | 3 | 15 | 18 | 20 | 56 |

### Discrimination analysis using conventional manual harvest traits

As a reference analysis, we evaluated whether conventional manual harvest traits could discriminate soil texture and moisture status using the same time-aware SVM framework. Using branch number, mean branch length and branching angle, harvest-based classifiers showed very strong discrimination of soil texture, with both the additive and time-varying models achieving an AUC of 0.978. This indicates that clay and silt loam produced large endpoint differences in coarse harvest-derived architecture. Moisture status was also separable using manual harvest traits, with the additive model achieving an AUC of 0.853 and the time-varying model increasing slightly to 0.862. The small gain from feature-by-day interactions suggests that, in the harvest-derived feature space, much of the treatment information is already captured by static trait differences. We interpret these results as a destructive-phenotyping reference rather than a formal upper bound for DeepRoot, because manual harvest measures post-washing, flattened root architecture rather than native in-soil 3D geometry.

**Figure S1.**
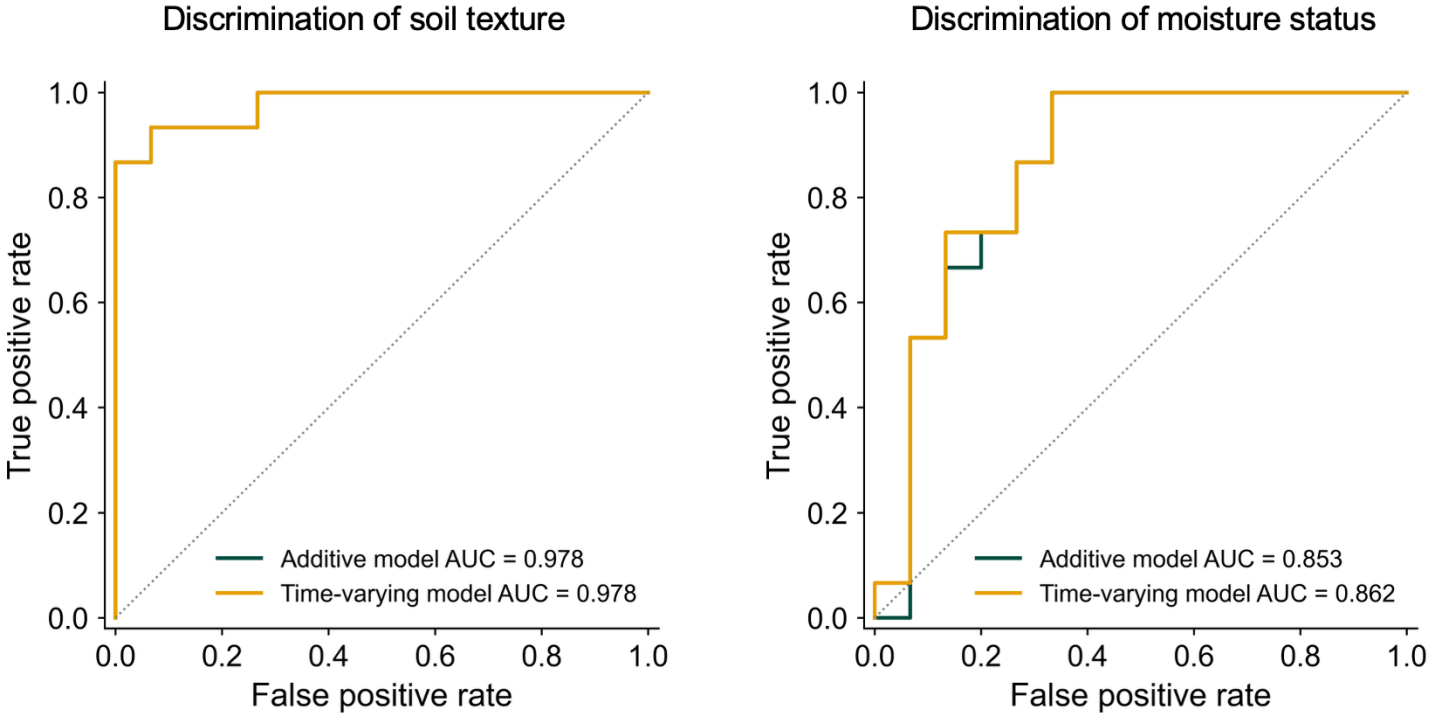
Harvest-based root traits discriminate soil texture and moisture status. Receiver operating characteristic curves show SVM-based classification using three manual harvest traits: branch number, mean branch length and branching angle. The additive model included days after planting and the three harvest-derived traits, whereas the time-varying model additionally included feature-by-day interaction terms. For soil texture discrimination, manual harvest traits strongly separated clay from silt loam, with both the additive and time-varying models achieving an AUC of 0.978. For moisture status discrimination, manual harvest traits also showed strong performance, with the AUC increasing modestly from 0.853 in the additive model to 0.862 in the time-varying model. These results provide a conventional destructive-phenotyping reference for treatment separability.

### Simulation of low-field MRI degradation

Synthetic training pairs were generated on the fly using a stochastic degradation model. Each high-resolution root MRI volume was first robustly normalized using the 0.001 and 0.999 intensity quantiles, with values clipped to the range [0,1]. A cubic training patch of 128 × 128 × 128 voxels was then generated using random rigid and non-rigid spatial augmentation. The augmentation included rotations sampled within ±10^∘^, isotropic scaling within ±15%, random translation, and a smooth nonlinear displacement field with random spatial support and displacement magnitude. This produced the clean high-resolution target patch after interpolation and re-normalization.

The target patch was then transformed into a degraded low-field input through a sequence of intensity, resolution and acquisition corruptions. First, contrast variation was introduced using a random gamma transform. Smooth multiplicative fields were then applied to mimic coil sensitivity or B1 inhomogeneity, slow intensity drift and spatially varying root–soil contrast. In addition, local signal dropout was applied probabilistically to simulate regions of weak root visibility under low signal-to-noise conditions.

Resolution degradation was simulated by anisotropic point-spread blurring followed by downsampling. For training, the low-resolution voxel-size ratio was sampled independently along each axis from 1.0 to 2.5. The sampled ratios were adjusted to yield integer low-resolution image dimensions. A separable Gaussian blur was then applied, with axis-specific blur widths proportional to the sampled resolution ratios, before the volume was downsampled and subsequently upsampled back to the original patch size.

MRI-like acquisition artifacts were simulated in k-space. The low-resolution image was Fourier transformed, then corrupted by line-to-line phase jitter, readout decay, rare k-space spikes and complex thermal noise. Phase jitter was applied along the phase-encoding axis. Readout decay was modeled as a frequency-dependent attenuation along the readout direction. Sparse k-space spikes were introduced with probability 0.05 to mimic structured ghosting or stripe artifacts. Complex k-space noise was scaled by the mean k-space magnitude, with noise amplitude sampled between 0.0005 and 0.006. The corrupted k-space was transformed back to image space using the inverse Fourier transform and converted to magnitude images.

Finally, Rician magnitude noise was added to the reconstructed low-resolution image, with noise standard deviation sampled between 0.005 and 0.06. The degraded image was normalized by its 0.999 intensity quantile and clipped to [0,1.5]. The clean target was scaled by the same factor and clipped to the same range, ensuring that the input and target remained intensity-consistent. The degraded low-resolution image was then upsampled to the target grid and paired with the clean high-resolution target for training.

This degradation process can be formulated as:

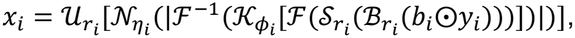

where *y_i_* is the clean high-resolution target patch. *b_i_* is a smooth multiplicative bias field. ℬ*_ri_* denotes anisotropic point-spread blurring. S*_ri_* denotes low-resolution resampling, ℱ and ℱ^−1^ are the Fourier and inverse Fourier transforms, K*_φi_* denotes k-space corruption, N*_ηi_* denotes Rician image noise, and U*_ri_* denotes interpolation back to the high-resolution image.

The learning objective was therefore to model the inverse mapping:

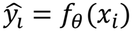

where *x_i_* is the simulated low-field input and *f_θ_* is the trained restoration network.

### Model training

The model was trained using the Adam optimizer with a learning rate of 10^−4^. Training was performed for 200 epochs with 100 iterations per epoch. In each iteration, the generator produced one paired input–target patch, which was passed to the network as a single-channel 3D tensor. The loss function was the voxel-wise L_1_ distance between the restored image and the high-resolution target,

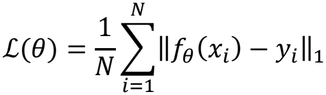

The L_1_ loss was used to encourage global recovery of thin root structures while limiting the over-smoothing often associated with squared-error objectives (i.e., L_2_ loss).

### Inference on LF-MRI volumes

For inference, each volume’s intensities were normalized using robust high-quantile scaling: negative values were clipped, and each volume was divided by its 0.999 intensity quantile. The volume was resampled to a target isotropic resolution, with the default target resolution set to 1 mm. The upsampled volume was then passed through the trained CNN. Network outputs were multiplied by the stored normalization scale to restore the original intensity range.

### Ablation of the LF-MRI prior

To assess the value of the acquisition-specific low-field MRI prior, we compared the proposed super-resolution model with a baseline trained using a generic degradation process containing only simple MRI artifacts that are often present at high fields. The prior-informed model more effectively reduced background noise and preserved fine root structures, producing sharper images and cleaner, more complete 3D segmentations across sampling dates. This ablation indicates that modeling the characteristic degradation patterns of low-field root MRI improves restoration beyond generic MRI augmentation.

**Figure S2.**
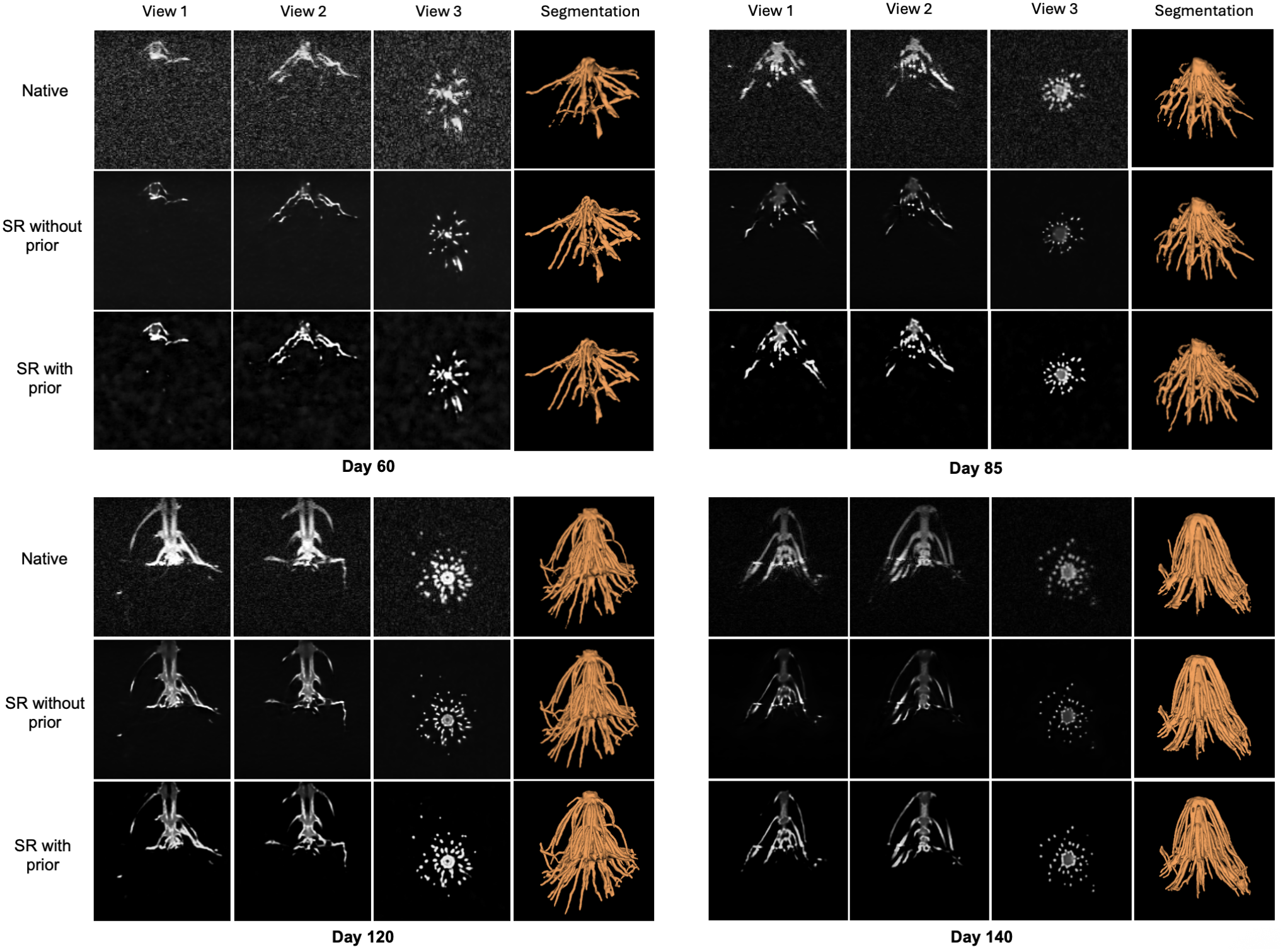
Ablation of the low-field MRI prior for super-resolution. Representative native MRI, super-resolved images without or with the LF-MRI prior, and corresponding 3D segmentations at days 60, 85, 120 and 140. Incorporating the prior better suppresses background noise and preserves fine root structures, yielding cleaner and more complete segmentations.

## References

1. Tripathi, P., Subedi, S., Khan, A. L., Chung, Y.-S. & Kim, Y. Silicon Effects on the Root System of Diverse Crop Species Using Root Phenotyping Technology. Plants 10, 885 (2021).

2. Lamb, A., Weers, B., McKinley, B., Rooney, W., Morgan, C., Marshall-Colon, A. & Mullet, J. Bioenergy sorghum’s deep roots: A key to sustainable biomass production on annual cropland. GCB Bioenergy 14, 132–156 (2022).

3. Li, A., Zhu, L., Xu, W., Liu, L. & Teng, G. Recent advances in methods for in situ root phenotyping. PeerJ 10, e13638 (2022).

4. Lynch, J. P. Harnessing root architecture to address global challenges. Plant J. 109, 415–431 (2022).

5. Bucksch, A., Burridge, J., York, L. M., Das, A., Nord, E., Weitz, J. S. & Lynch, J. P. Image-Based High-Throughput Field Phenotyping of Crop Roots. PLANT Physiol. 166, 470–486 (2014).

6. Takahashi, H. & Pradal, C. Root phenotyping: important and minimum information required for root modeling in crop plants. Breed. Sci. 71, 109–116 (2021).

7. Metzner, R., Eggert, A., van Dusschoten, D., Pflugfelder, D., Gerth, S., Schurr, U., Uhlmann, N. & Jahnke, S. Direct comparison of MRI and X-ray CT technologies for 3D imaging of root systems in soil: potential and challenges for root trait quantification. Plant Methods 11, 17 (2015).

8. Mooney, S. J., Pridmore, T. P., Helliwell, J. & Bennett, M. J. Developing X-ray Computed Tomography to non-invasively image 3-D root systems architecture in soil. Plant Soil 352, 1–22 (2012).

9. Gregory, P. J., Hutchison, D. J., Read, D. B., Jenneson, P. M., Gilboy, W. B. & Morton, E. J. Non-invasive imaging of roots with high resolution X-ray micro-tomography. Plant Soil 255, 351–359 (2003).

10. Miyoshi, Y., Nagao, Y., Yamaguchi, M., Suzui, N., Yin, Y.-G., Kawachi, N., Yoshida, E., Takyu, S., Tashima, H., Yamaya, T., Kuya, N., Teramoto, S. & Uga, Y. Plant root PET: visualization of photosynthate translocation to roots in rice plant. J. Instrum. 16, C12018 (2021).

11. Garbout, A., Munkholm, L. J., Hansen, S. B., Petersen, B. M., Munk, O. L. & Pajor, R. The use of PET/CT scanning technique for 3D visualization and quantification of real-time soil/plant interactions. Plant Soil 352, 113–127 (2012).

12. Karve, A. A., Alexoff, D., Kim, D., Schueller, M. J., Ferrieri, R. A. & Babst, B. A. In vivo quantitative imaging of photoassimilate transport dynamics and allocation in large plants using a commercial positron emission tomography (PET) scanner. BMC Plant Biol. 15, 273 (2015).

13. Pflugfelder, D., Metzner, R., van Dusschoten, D., Reichel, R., Jahnke, S. & Koller, R. Non-invasive imaging of plant roots in different soils using magnetic resonance imaging (MRI). Plant Methods 13, 102 (2017).

14. van Dusschoten, D., Metzner, R., Kochs, J., Postma, J. A., Pflugfelder, D., Bühler, J., Schurr, U. & Jahnke, S. Quantitative 3D Analysis of Plant Roots Growing in Soil Using Magnetic Resonance Imaging. Plant Physiol. 170, 1176–1188 (2016).

15. Perelman, A., Lazarovitch, N., Vanderborght, J. & Pohlmeier, A. Quantitative imaging of sodium concentrations in soil-root systems using magnetic resonance imaging (MRI). Plant Soil 454, 171–185 (2020).

16. Zappala, S., Helliwell, J. R., Tracy, S. R., Mairhofer, S., Sturrock, C. J., Pridmore, T., Bennett, M. & Mooney, S. J. Effects of X-Ray Dose On Rhizosphere Studies Using X-Ray Computed Tomography. PLoS ONE 8, e67250 (2013).

17. Dhondt, S., Vanhaeren, H., Van Loo, D., Cnudde, V. & Inzé, D. Plant structure visualization by high-resolution X-ray computed tomography. Trends Plant Sci. 15, 419–422 (2010).

18. Bagnall, G. C., Koonjoo, N., Altobelli, S. A., Conradi, M. S., Fukushima, E., Kuethe, D. O., Mullet, J. E., Neely, H., Rooney, W. L., Stupic, K. F., Weers, B., Zhu, B., Rosen, M. S. & Morgan, C. L. S. Low-field magnetic resonance imaging of roots in intact clayey and silty soils. Geoderma 370, 114356 (2020).

19. Bagnall, G. C., Altobelli, S. A., Conradi, M. S., Fabich, H. T., Fukushima, E., Koonjoo, N., Kuethe, D. O., Rooney, W. L., Stupic, K. F., Sveinsson, B., Weers, B., Rajan, N., Rosen, M. S. & Morgan, C. L. S. Design and demonstration of a low-field magnetic resonance imaging rhizotron for in-field imaging of energy sorghum roots. Plant Phenome J. 5, e20038 (2022).

20. Blystone, S., Nuixe, M., Traoré, A. S., Cochard, H., Picon-Cochard, C. & Pagés, G. Towards portable MRI in the plant sciences. Plant Methods 20, 31 (2024).

21. Liu, S., Barrow, C. S., Hanlon, M., Lynch, J. P. & Bucksch, A. DIRT/3D: 3D root phenotyping for field-grown maize (Zea mays). Plant Physiol. 187, 739–757 (2021).

22. Gerth, S., Claußen, J., Eggert, A., Wörlein, N., Waininger, M., Wittenberg, T. & Uhlmann, N. Semiautomated 3D Root Segmentation and Evaluation Based on X-Ray CT Imagery. Plant Phenomics 2021, 8747930 (2021).

23. Zeng, D., Li, M., Jiang, N., Ju, Y., Schreiber, H., Chambers, E., Letscher, D., Ju, T. & Topp, C. N. TopoRoot: a method for computing hierarchy and fine-grained traits of maize roots from 3D imaging. Plant Methods 17, 127 (2021).

24. Isensee, F., Jaeger, P. F., Kohl, S. A. A., Petersen, J. & Maier-Hein, K. H. nnU-Net: a self-configuring method for deep learning-based biomedical image segmentation. Nat. Methods 18, 203–211 (2021).

25. Zhang, M., Wu, Y., Zhang, H., Qin, Y., Zheng, H., Tang, W., Arnold, C., Pei, C., Yu, P., Nan, Y., Yang, G., Walsh, S., Marshall, D. C., Komorowski, M., Wang, P., Guo, D., Jin, D., Wu, Y., Zhao, S., Chang, R., Zhang, B., Lu, X., Qayyum, A., Mazher, M., Su, Q., Wu, Y., Liu, Y., Zhu, Y., Yang, J., Pakzad, A., Rangelov, B., Estepar, R. S. J., Espinosa, C. C., Sun, J., Yang, G.-Z. & Gu, Y. Multi-site, Multi-domain Airway Tree Modeling. Med. Image Anal. 90, 102957 (2023).

26. Lo, P., van Ginneken, B., Reinhardt, J. M., Yavarna, T., de Jong, P. A., Irving, B., Fetita, C., Ortner, M., Pinho, R., Sijbers, J., Feuerstein, M., Fabijanska, A., Bauer, C., Beichel, R., Mendoza, C. S., Wiemker, R., Lee, J., Reeves, A. P., Born, S., Weinheimer, O., van Rikxoort, E. M., Tschirren, J., Mori, K., Odry, B., Naidich, D. P., Hartmann, I., Hoffman, E. A., Prokop, M., Pedersen, J. H. & de Bruijne, M. Extraction of Airways From CT (EXACT’09). IEEE Trans. Med. Imaging 31, 2093–2107 (2012).

27. Veihmeyer, F. J. & Hendrickson, A. H. Soil density and root penetration. Soil Sci. 65, 487–494 (1948).

28. Taylor, H. M. & Gardner, H. R. Penetration of cotton seedling taproots as influenced by bulk density, moisture content, and strength of soil. Soil Sci. 96, 153–156 (1963).

29. Atkinson, J. A., Pound, M. P., Bennett, M. J. & Wells, D. M. Uncovering the hidden half of plants using new advances in root phenotyping. Curr. Opin. Biotechnol. 55, 1–8 (2019).

33. Correa, J., Postma, J. A., Watt, M. & Wojciechowski, T. Soil compaction and the architectural plasticity of root systems. J. Exp. Bot. 70, 6019–6034 (2019).

34. Peralta Ogorek, L. L., Gao, Y., Farrar, E. & Pandey, B. K. Soil compaction sensing mechanisms and root responses. Trends Plant Sci. 30, 565–575 (2025).

35. Lynch, J. P. Steep, cheap and deep: an ideotype to optimize water and N acquisition by maize root systems. Ann. Bot. 112, 347–357 (2013).

36. Zhan, A., Schneider, H. & Lynch, J. P. Reduced Lateral Root Branching Density Improves Drought Tolerance in Maize. Plant Physiol. 168, 1603–1615 (2015).

37. Koonjoo, N., Zhu, B., Bagnall, G. C., Bhutto, D. & Rosen, M. S. Boosting the signal-to-noise of low-field MRI with deep learning image reconstruction. Sci. Rep. 11, 8248 (2021).

38. Gagliardo, C., Feraco, P., Contrino, E., D’Angelo, C., Geraci, L., Salvaggio, G., Gagliardo, A., La Grutta, L., Midiri, M. & Marrale, M. Ultra-low-field MRI: a David versus Goliath challenge in modern imaging. Radiol. Med. (Torino) 130, 2012–2029 (2025).

39. Zhu, B., Liu, J. Z., Cauley, S. F., Rosen, B. R. & Rosen, M. S. Image reconstruction by domain-transform manifold learning. Nature 555, 487–492 (2018).

40. Zhao, Y., Ding, Y., Lau, V., Man, C., Su, S., Xiao, L., Leong, A. T. L. & Wu, E. X. Whole-body magnetic resonance imaging at 0.05 Tesla. Science 384, eadm7168 (2024).

41. Yushkevich, P. A., Pashchinskiy, A., Oguz, I., Mohan, S., Schmitt, J. E., Stein, J. M., Zukić, D., Vicory, J., McCormick, M., Yushkevich, N., Schwartz, N., Gao, Y. & Gerig, G. User-Guided Segmentation of Multi-modality Medical Imaging Datasets with ITK-SNAP. Neuroinformatics 17, 83–102 (2019).

42. Kirchhoff, Y., Rokuss, M. R., Roy, S., Kovacs, B., Ulrich, C., Wald, T., Zenk, M., Vollmuth, P., Kleesiek, J., Isensee, F. & Maier-Hein, K. Skeleton Recall Loss for Connectivity Conserving and Resource Efficient Segmentation of Thin Tubular Structures. in Computer Vision – ECCV 2024 218–234 (Springer Nature Switzerland, 2024). doi:10.1007/978-3-031-72980-5_13.

43. Horn, J., Zhao, Y., Wandel, N., Landl, M., Schnepf, A. & Behnke, S. Robust Skeletonization for Plant Root Structure Reconstruction from MRI. in 2020 25th International Conference on Pattern Recognition (ICPR) 10689–10696 (IEEE, Milan, Italy, 2021). doi:10.1109/ICPR48806.2021.9413045.

